# Extracellular Calcium and Magnesium Regulate Platelet Signaling, Aggregation, and Responsiveness to P2Y_12_ Inhibition

**DOI:** 10.64898/2026.12.05.771641

**Authors:** Angela Li, Xiangning Liu, Zander Pinson, Hong Yue, Julia Roberts Coleman, Wei Li

**Affiliations:** Division of Trauma, Critical Care, and Burn Department of Surgery, The Ohio State University, Columbus, Ohio, USA; Department of Biomedical Sciences, Joan C. Edwards School of Medicine at Marshall University, Huntington, West Virginia, USA

**Keywords:** Calcium, magnesium, platelet aggregation, platelet aggregation inhibitors, P2Y_12_

## Abstract

**Background:** Sodium citrate is widely used in platelet function assays but reduces extracellular calcium (Ca^2+^) and magnesium (Mg^2+^) availability. Whether this alters platelet responsiveness and the assessment of antiplatelet drug efficacy remains incompletely understood.

**Objectives:** To determine the effects of extracellular Ca^2+^ and Mg^2+^ replenishment on platelet function, intracellular signaling, and responsiveness to P2Y_12_ inhibition.

**Patients/Methods:** Platelet adhesion and thrombus formation under arterial flow and adenosine diphosphate (ADP)-induced platelet aggregation were evaluated using citrated murine whole blood and platelet-rich plasma, respectively, with or without Ca^2+^ and Mg^2+^ replenishment (1 mM each). Platelet responsiveness to clopidogrel and cangrelor was assessed. ADP-induced intracellular signaling was examined in murine and human apheresis platelets.

**Results:** Combined Ca^2+^ and Mg^2+^ replenishment markedly enhanced platelet adhesion and thrombus formation under arterial flow. Although replenishment of either cation alone enhanced ADP-induced aggregation, combined replenishment promoted rapid, robust, and irreversible aggregation. Ca^2+^ and Mg^2+^ replenishment enhanced sustained AKT phosphorylation and ADP-induced suppression of the cyclic adenosine monophosphate/protein kinase A signaling pathway. Notably, clopidogrel and cangrelor exerted greater inhibitory effects on ADP-induced aggregation in the absence of divalent cation replenishment. Combined replenishment alone did not induce detectable platelet aggregation, and thrombin inhibition did not affect ADP-induced aggregation.

**Conclusions:** Extracellular Ca^2+^ and Mg^2+^ exert complementary effects on platelet activation and aggregation and are important for optimal ADP-induced signaling. Conventional platelet aggregation assays without divalent cation replenishment may overestimate the inhibitory efficacy of P2Y_12_ antagonists. These findings underscore the importance of controlling extracellular divalent cation availability in platelet function assays.

**Essentials:**

- Citrate anticoagulation reduces extracellular calcium and magnesium availability.
- Divalent cation regulation of platelet function and P2Y_12_ inhibition was investigated.
- Calcium and magnesium exert complementary effects on platelet signaling and aggregation.
- Citrated platelet assays may overestimate the inhibitory efficacy of P2Y_12_ antagonists.

**Data Sharing Statement:** All data supporting the findings of this study are included in the manuscript. Original data are available from the corresponding author, Dr. Wei Li, upon reasonable request.

## Introduction

Platelets play essential roles in hemostasis and thrombosis, with dysregulated platelet activation contributing to the pathogenesis of cardiovascular and cerebrovascular diseases [1–3]. Upon vascular injury, platelet interactions with exposed subendothelial collagen, and immobilized von Willebrand factor initiate intracellular signaling that promotes platelet adhesion and activation. These responses are further amplified by soluble agonists, particularly adenosine diphosphate (ADP), thromboxane A_2_ (TXA_2_), and thrombin, leading to integrin αIIbβ3 activation, platelet recruitment, stable aggregation, and thrombus growth [4–6]. Given its critical role in sustaining platelet activation and aggregation, the ADP receptor P2Y_12_ is an established therapeutic target for antiplatelet drugs used in the prevention and treatment of arterial thrombotic diseases [7, 8].

Calcium (Ca^2+^) is a central second messenger in platelet signal transduction. Magnesium (Mg^2+^) also plays an important role in platelet function, although its regulatory effects on platelet aggregation remain controversial [9–11]. Agonist-induced intracellular Ca^2+^ mobilization and subsequent Ca^2+^ influx regulate granule secretion, cytoskeletal remodeling, and integrin αIIbβ3 activation [12–14]. In addition, extracellular Ca^2+^ and Mg^2+^ directly regulate integrin ligand binding and function through specific cation-binding sites [15, 16]. ADP induces platelet activation through coordinated signaling via the P2Y_1_ and P2Y_12_ receptors, which couple to Gαq and Gαi, respectively. P2Y_1_/Gαq signaling promotes PLCβ-mediated intracellular Ca^2+^ mobilization and initiates platelet activation, whereas P2Y_12_/Gαi signaling suppresses the cAMP/PKA pathway, facilitating sustained integrin αIIbβ3 activation and stable aggregation [17, 18]. Gβγ-mediated activation of the PI3K/AKT pathway and crosstalk between P2Y_1_- and P2Y_12_-mediated signaling further amplify platelet activation [19, 20]. However, the individual and combined contributions of extracellular Ca^2+^ and Mg^2+^ to these signaling responses and sustained platelet aggregation remain incompletely understood.

Platelet function testing is widely used to evaluate hemostasis, diagnose platelet disorders, and assess responsiveness to antiplatelet therapy [21–23]. Sodium citrate is commonly used as an anticoagulant in these assays but chelates both extracellular Ca^2+^ and Mg^2+^, potentially altering platelet signaling and function. Despite the widespread use of citrated blood and platelet-rich plasma (PRP) in experimental and clinical settings, Ca^2+^ and Mg^2+^ are not routinely replenished in conventional platelet aggregation assays [24]. Whether reduced extracellular divalent cation availability compromises platelet responsiveness in vitro and influences the assessment of P2Y_12_ antagonist efficacy remains incompletely understood. Moreover, whether divalent cation replenishment introduces thrombin-dependent effects that confound the interpretation of agonist-induced platelet responses warrants investigation.

In this study, we tested the hypothesis that extracellular Ca^2+^ and Mg^2+^ replenishment enhances platelet adhesion, aggregation, and intracellular signaling and modulates platelet responsiveness to P2Y_12_ inhibition. Using citrated murine whole blood and PRP, we investigated the effects of divalent cation replenishment (1 mM each) on platelet function and assessed whether thrombin activity contributes to these effects. We further examined the effects of divalent cation replenishment on ADP-induced intracellular signaling in murine and human apheresis platelets.

## Materials and Methods

### Blood collection from wild-type mice and platelet-rich plasma preparation

Wild-type C57BL/6J breeding mice were purchased from The Jackson Laboratory (Bar Harbor, ME) and maintained by inbreeding in the Animal Research Facility at Marshall University. Male and female mice aged 10-12 weeks were used in this study. Following anesthesia with ketamine/xylazine (100/10 mg/kg, i.p.), the inferior vena cava (IVC) was exposed through a laparotomy, and blood was collected by IVC venipuncture using a 22-gauge needle attached to a 1-mL syringe preloaded with 95 or 100 µL of 0.109 M sodium citrate, depending on if female or male mice will be used [25, 26]. After blood collection, the needle was removed to minimize shear stress, and the blood was gently transferred into a 2-mL microcentrifuge tube. The tube was gently inverted 3-4 times to ensure thorough mixing of the blood with the anticoagulant. A separate cohort of mice received clopidogrel (10 mg/kg/day), suspended in 2% sodium carboxymethylcellulose (Na-CMC), by oral gavage for three consecutive days. Blood was collected 3 h after the final dose. Vehicle control mice received Na-CMC alone following the same administration regimen.

Freshly prepared modified Tyrode’s buffer (137 mM NaCl, 12 mM NaHCO_3_, 2.7 mM KCl, 0.4 mM Na_2_HPO_4_, 1 mg/mL glucose, 3.5 mg/mL BSA, and 5 mM HEPES, pH 7.4, 37 °C) was added at 0.7 volumes of the blood sample, followed by gentle inversion 3-4 times. The blood was then centrifuged (Eppendorf, Centrifuge 5415C) at 100 x g for 10 min at room temperature to separate red blood cells, the buffy coat, and PRP [27, 28]. The upper two thirds of the PRP layer was carefully transferred into a

1.5 mL microcentrifuge tube to avoid contamination with red and white blood cells, maintained at room temperature and used within 3 hours. The remaining blood was further centrifuged at 13,000 rpm (Eppendorf, Centrifuge 5415C) for 15 seconds at room temperature to pellet residual cells. The supernatant, defined as platelet-poor plasma (PPP), was transferred to a clean 1.5 mL microcentrifuge tube and kept at room temperature for subsequent assays. Platelet counts in PRP were determined using a hemocytometer, and platelet suspensions were adjusted to a final concentration of 2.5 x 10^8^ platelets/mL using the corresponding PPP prior to use [25–27, 29, 30].

All animal procedures were approved by the Institutional Animal Care and Use Committee at Marshall University (Protocol Number 1033528) and performed in accordance with the Guide for the Care and Use of Laboratory Animals (National Institutes of Health).

### Platelet adhesion and thrombus formation under arterial flow

A Vena8 Fluoro+ 8-channel microfluidic flow chamber (Cellix, Ireland) was perfused with 12 µL of collagen (100 µg/mL, P/N 385) and incubated overnight at 4 °C in a humidified chamber to coat the channel surfaces [25, 27]. The channels were subsequently washed with approximately 300 µL of sterile PBS to remove unbound collagen. The flow chamber was mounted on the stage of a Leica DMi8 inverted microscope (Leica Microsystems, Boston, MA) equipped with an L200 Illumination System (Prior Scientific, Rockland, MA) and connected to an ExiGo pump controlled by SmartFlo software (Cellix, Ireland) on an Apple iPad. Time-lapse images were acquired at 50 frames per second using a 10 X objective and an Excelis™ 16 MEGAPIXEL CMOS Microscopy Camera (Accu-Scope, Commack, NY) operated with CaptaVision+™ software (Accu-Scope).

Whole blood collected from wild-type mice was divided into two 450-µL aliquots. Blood cells were fluorescently labeled with rhodamine 6G (Sigma-Aldrich, USA) at a final concentration of 25 µg/mL for 2 min at room temperature before perfusion. One aliquot was supplemented with Ca^2+^ and Mg^2+^, each at a final added concentration of 1 mM, immediately before perfusion, whereas the other was perfused without divalent cation replenishment. Blood samples were perfused through the collagen-coated channels at a wall shear stress of 65 dyn/cm^2^ for 3 min, followed by PBS perfusion at the same flow rate for an additional 3 min to remove nonadherent platelets and reduce background fluorescence. Fluorescence images were acquired at five manufacturer-designated positions within each channel. The percentage of the imaging field occupied by adherent platelet aggregates was quantified using ImageJ software (version 1.54g, NIH). The mean percentage of surface coverage across the five imaging fields was calculated for each experimental condition in each mouse [25, 27].

### ADP-induced platelet aggregation

Platelet aggregation was measured by light transmission aggregometry using a 4-channel Chrono-log Model 700 aggregometer (Chrono-log Corp., Havertown, PA, USA), as reported in many of our previous studies [29, 31–33]. For each reaction, 400 μL of PRP (2.5 x 10^8^ platelets/mL) was added to glass cuvette (Cat# 312, Chrono-log) containing a disposable stir bar (Cat#311, Chrono-log). After equilibrating at 37 °C for at least 5 min, 4 μL of 100 mM CaCl_2_, 100 mM MgCl_2_, or 100 mM CaCl_2_/100 mM MgCl_2_ mixture was added to the reaction to achieve a final concentration of approximately 1 mM Ca^2+^, 1 mM Mg^2+^, or their combination. PBS served as control. Immediately following adding the cations, ADP (1 mM) stock solution was added to reach a final concentration of 2.5 μM ADP. Constant stirring at 1,200 rpm was maintained throughout the measurements. Aggregation was recorded until the tracing curve reversed or reached the plateau for 2-3 minutes.

To determine whether extracellular Ca^2+^ and Mg^2+^ availability influences the inhibitory effect of cangrelor on ADP-induced platelet aggregation, PRP from two mice was pooled, adjusted to 2.5 × 10 platelets/mL, and divided into four 400-µL aliquots. Aliquots were incubated with cangrelor (5 nM) or PBS (vehicle) for 5 min, followed by supplementation with Ca²⁺ and Mg²⁺ (1 mM each) or an equivalent volume of PBS. Platelet aggregation was induced by ADP (2.5 µM) and simultaneously monitored using a four-channel aggregometer. All incubations and aggregation measurements were performed under continuous stirring at 1,200 rpm.

To determine whether Ca^2+^ and Mg^2+^ replenishment alone induces platelet shape change or aggregation, platelet suspensions were continuously stirred at 1,200 rpm for 6 min following divalent cation replenishment in the absence of ADP stimulation. In a separate set of experiments, to assess whether thrombin activity contributes to the enhanced ADP-induced platelet aggregation following divalent cation replenishment, D-phenylalanyl-L-prolyl-L-arginine chloromethyl ketone (PPACK), an irreversible thrombin inhibitor, was added to the platelet suspensions at a final concentration of 1 µM immediately before Ca^2+^ and Mg^2+^ replenishment and subsequent ADP stimulation.

PPP was used in the reference channel. Light transmission aggregation curves were recorded using AGGRO/LINK^®^8 software (version 1.29.29-31), with PRP and PPP defining 0% and 100% light transmission, respectively. Platelet aggregation was quantified as the maximal percentage of aggregation reached during the recording period.

### ADP-induced platelet signaling activation

PRP prepared from 7-8 wild-type (WT) mice was pooled, and the platelet concentration was adjusted to 2.5 × 10^8^ platelets/mL using the corresponding PPP. The platelet suspension was then divided into eight 600-µL aliquots, four of which were supplemented with Ca^2+^ and Mg^2+^, each at a final added concentration of 1 mM, whereas the remaining four aliquots received no divalent cation replenishment. One aliquot from each group served as an unstimulated baseline control (0 min) and was immediately centrifuged without ADP stimulation. The remaining three aliquots in each group were stimulated with ADP at a final concentration of 2.5 µM immediately after divalent cation replenishment or under non-replenished conditions. All stimulation reactions were performed on a rotator at 60 rpm. At 1, 3, and 5 min after ADP stimulation, EDTA was added to the corresponding aliquots at a final concentration of 2 mM to terminate the stimulation period. Immediately after EDTA addition, platelets were pelleted by centrifugation at 13,000 rpm for 15 s using a Fisherbrand™ accuSpin 17 centrifuge. The supernatants were discarded, and the platelet pellets were lysed in 100 µL of RIPA buffer supplemented with Halt™ Protease and Phosphatase Inhibitor Single-Use Cocktail, EDTA-free (100 x) (Thermo Fisher Scientific, Cat. No. 78443). The lysates were subjected to two 20-s sonication cycles at 30% power output, with a 30-s cooling interval in ice water between cycles. Following centrifugation at 12,000 g for 10 min at 4 °C, the supernatants were transferred to fresh, prechilled tubes. Protein concentrations were determined using the Bradford assay.

Platelet lysates were adjusted to a protein concentration of 2 µg/µL using RIPA lysis buffer, mixed with an equal volume of 2x Laemmli sample buffer containing 715 mM 2-mercaptoethanol, and denatured at 95 °C for 5 min. Equal amounts of total protein (30 µg per sample) were separated by SDS-PAGE on 7.5% or 10% polyacrylamide gels and transferred onto polyvinylidene difluoride (PVDF) membranes using standard procedures. Membranes were blocked with 5% nonfat dry milk in Tris-buffered saline containing 0.1% Tween-20 (TBST) for 1 h at room temperature and subsequently incubated with primary antibodies overnight at 4 °C. Following three 15-min washes with TBST, membranes were incubated with the appropriate secondary antibodies for 1 h at room temperature. After additional washes with TBST, immunoreactive bands were detected using SuperSignal™ West Pico or West Dura enhanced chemiluminescent substrates (Thermo Fisher Scientific). Chemiluminescent signals were visualized by exposure to X-ray film or captured using a FluorChem imaging system. Band intensities were quantified by densitometric analysis using ImageJ software (version 1.54g, NIH), and relative protein levels were normalized to the corresponding loading controls.

### Studies using human apheresis platelets

Human apheresis platelets were obtained from the Division of Transfusion Medicine and Apheresis at The Ohio State University Wexner Medical Center. Platelets were collected from healthy donors using the Trima Accel Automated Blood Collection System and stored in plasma containing 40 mL of acid citrate dextrose solution A (ACD-A) per 300 mL of platelet suspension. Platelets were maintained under standard blood bank storage conditions at 22 ± 2 °C in a Helmer incubator with continuous agitation at approximately 60 rpm.

For signaling studies, the platelet suspension (∼ 1 billion platelets/mL) was divided into 9 aliquots (1,000 µL/each). One aliquot served as control without any treatment. Four aliquots were supplemented with Ca^2+^ and Mg^2+^, each at a final added concentration of 1 mM, whereas the remaining four aliquots received no divalent cation replenishment. Platelets were stimulated with ADP at a final concentration of 20 µM for 1, 3, 5, and 10 min at room temperature on a rotator at 60 rpm. The stimulation periods were terminated by adding EDTA at a final concentration of 2 mM. Platelets were immediately pelleted by centrifugation and lysed in RIPA buffer, and protein concentrations were determined. Thirty micrograms of total protein per sample were subjected to SDS-PAGE and Western blot analysis.

### Reagents

ADP and collagen were purchased from Chrono-log (Havertown, PA). D-phenylalanyl-L-prolyl-L-arginine chloromethyl ketone (#37489) and Cangrelor (#22086) were from Cayman Chemical (Ann Arbor, Michigan). Halt™ Protease and Phosphatase Inhibitor Cocktail, SuperSignal West Pico PLUS Kit, and SuperSignal West Dura Kit were from ThermoScientific (Waltham, MA). Bradford assay kit and PVDF membrane were from Bio-Rad Laboratories (Hercules, CA). Antibodies to phosphorylated AKT (p-AKT, 4060S), pan-AKT (T-AKT, 2920S), phosphorylated PKA C [p-PKA C (Thr197), 4781S), pan-PKA (T-PKA, 5842S), HRP-conjugated Pan-actin (12748S), HRP-conjugated anti-Rabbit (7074S) IgG secondary antibody were purchased from Cell Signaling Technology (Danvers, MA). Other chemicals and reagents were obtained from Sigma-Aldrich Chemical Co. (St Louis, MO) unless otherwise specified.

### Statistics

Comparisons between two groups were performed using paired or unpaired, two-tailed Student’s *t*-tests, as appropriate for the experimental design. Data are presented as the mean ± SEM, where appropriate. For Western blot analyses of murine platelet signaling, two independent experiments were performed, each using pooled PRP from 7-8 mice. Representative Western blot images and mean densitometric values from the two independent experiments are presented in the main figures, with individual experimental results provided in the Supplemental Figures. For human platelet signaling studies, samples from three independent donors were analyzed. Data are presented as mean values, with individual donor results shown in the Supplemental Figures. All statistical analyses were performed using GraphPad Prism (version 11.0.0 for Windows; GraphPad Software, San Diego, CA, USA). A *P* value < 0.05 was considered statistically significant.

## Results

### Replenishment of Ca^2+^ and Mg^2+^ promotes optimal platelet adhesion, activation, and aggregation

Using mice aged 10-12 weeks or older, we routinely collected approximately 850-900 µL of whole blood from female mice and 900-1,100 µL from males by IVC venipuncture. To maintain a consistent blood-to-sodium citrate ratio of approximately 9:1, we standardized the collected blood volumes to 850 µL for females and 900 µL for males, using 95 µL and 100 µL of 0.109 M sodium citrate, respectively.

Among physiologically relevant divalent cations, Ca^2+^ and Mg^2+^ play critical roles in platelet activation and aggregation, and both are chelated by citrate. Because collagen-induced platelet adhesion and activation depend on Ca^2+^-dependent signaling pathways [29, 34, 35], we first performed a flow chamber assay to determine whether citrate anticoagulation substantially reduces extracellular divalent cation availability, thereby impairing platelet adhesion and thrombus formation. As shown in **Fig. 1A**, perfusion of citrated whole blood resulted in sparse platelet adhesion and minimal aggregation on the collagen-coated surface. In contrast, supplementation with both Ca^2+^ and Mg^2+^, each at a final added concentration of 1 mM, markedly enhanced platelet adhesion and aggregation, resulting in an approximately sixfold increase in the surface area covered by platelet aggregates compared with the condition without divalent cation replenishment. These findings indicate that citrate anticoagulation substantially reduces the availability of divalent cations, thereby impairing platelet function, and that replenishment of Ca^2+^ and Mg^2+^ is important for efficient platelet adhesion, aggregation, and thrombus formation on collagen-coated surfaces under arterial flow conditions.

**Fig. 1.**
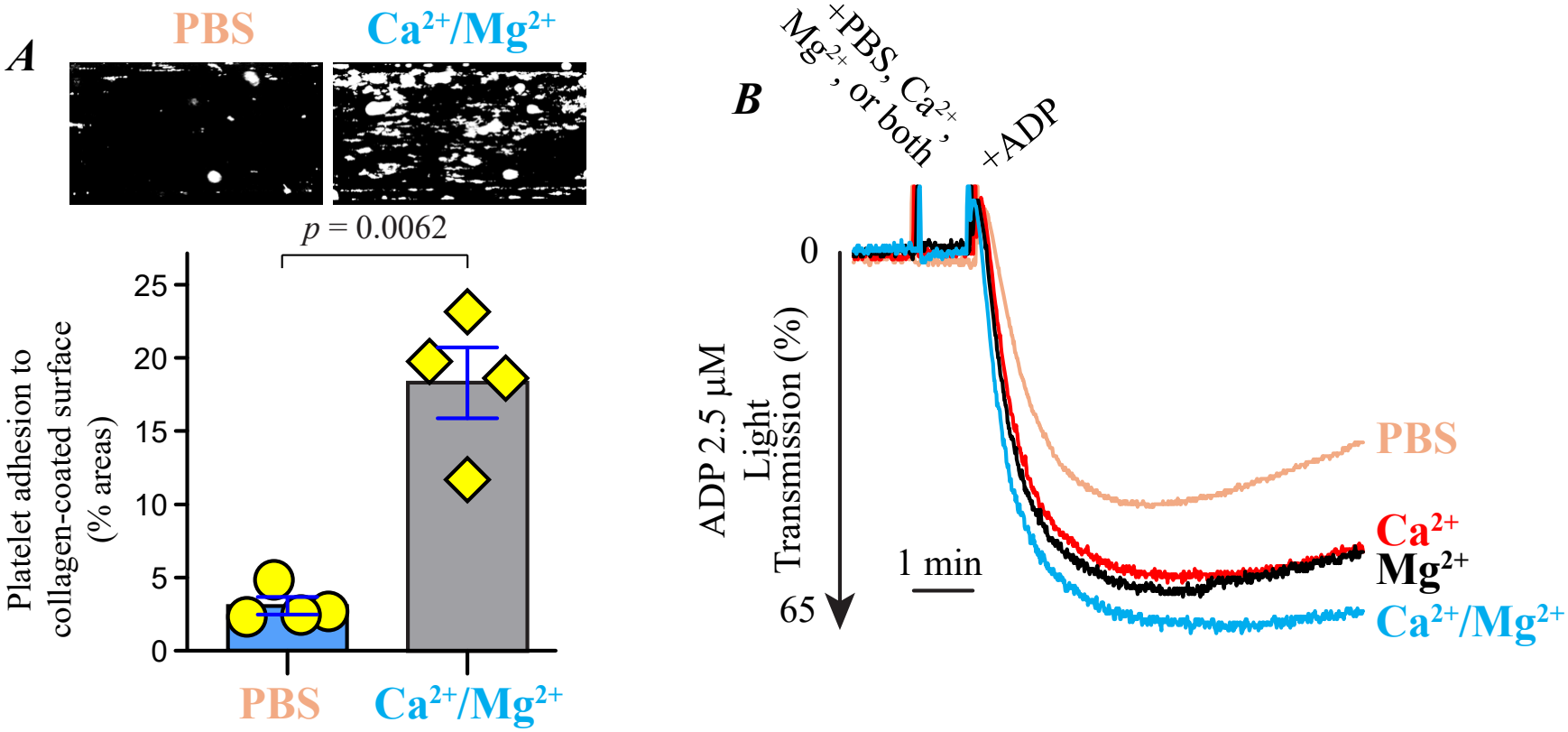
Replenishment of Ca^2+^ and Mg^2+^ promotes optimal platelet adhesion, activation, and aggregation. **(A)** Citrated whole blood from each mouse was divided into two aliquots, labeled with rhodamine 6G (25 µg/mL), and perfused through collagen-coated flow chambers with or without Ca^2+^ and Mg^2+^ replenishment (1 mM each) at a wall shear stress of 65 dyn/cm². Images of adherent platelet aggregates were acquired at five manufacturer-designated locations in each channel. The area covered by platelet aggregates in each image was quantified, and the mean of the five measurements was used to represent each mouse under each experimental condition. *n* = 4 mice. **(B)** Platelet-rich plasma (PRP) from two WT mice was pooled, adjusted to 2.5 × 10^8^ platelets/mL with the corresponding platelet-poor plasma (PPP), and divided into four 400-µL aliquots. Platelet aggregation was induced by ADP (2.5 µM) following supplementation with PBS (vehicle), CaCl_2_ (1 mM), MgCl_2_ (1 mM), or both CaCl_2_ and MgCl_2_ (1 mM each). Platelet aggregation was simultaneously monitored by light transmission aggregometry at 37 °C under continuous stirring at 1,200 rpm.

ADP is a key secondary agonist released from platelet dense granules that amplifies platelet activation and aggregation through P2Y_1_- and P2Y_12_-mediated signaling. Because extracellular Ca^2+^ and Mg^2+^ regulate platelet signaling and integrin αIIbβ3 function, we next examined the individual and combined effects of Ca^2+^ and Mg^2+^ replenishment on ADP-induced platelet aggregation in citrated PRP. For these experiments, PRP from two mice was pooled and divided into four 400-µL aliquots for simultaneous analysis using a four-channel aggregometer, thereby minimizing intersample variability. As shown in **Fig. 1B** and **Supplemental Figs. 1A and 1B**, which represent three independent biological replicates, ADP-induced platelet aggregation was weak, inconsistent, and rapidly reversible in the absence of divalent cations. Supplementation with either Ca^2+^ or Mg^2+^ alone, each at a final added concentration of 1 mM, significantly enhanced ADP-induced platelet aggregation to comparable peak levels, although aggregation remained reversible. Notably, combined supplementation with Ca^2+^ and Mg^2+^ (1 mM each) further enhanced aggregation compared with either cation alone, promoted a more sustained response. These findings suggest that Ca^2+^ and Mg^2+^ exert complementary effects on ADP-induced platelet aggregation, with their combined replenishment promoting a more robust and sustained aggregation response. Accordingly, combined Ca^2+^ and Mg^2+^ supplementation was used in subsequent experiments.

### Replenishment of Ca^2+^ and Mg^2+^ promotes optimal ADP-induced platelet aggregation

To further demonstrate the importance of Ca^2+^ and Mg^2+^ in ADP-induced platelet aggregation, PRP prepared from the same mouse was divided into two aliquots and subjected to parallel aggregation assays. One aliquot was supplemented with the mixture solution of Ca^2+^ and Mg^2+^ (1 mM each) immediately before ADP stimulation, whereas the other was stimulated with ADP without divalent cation replenishment. As shown in **Fig. 2A** and **Fig. 2B**, in the presence of supplemental Ca^2+^ and Mg^2+^, platelets responded rapidly to ADP, initiating aggregation immediately after a brief shape-change phase (∼2 s), and aggregation proceeded rapidly, reaching a maximal aggregation of 69.4 ± 16.33% in 5-6 min. In contrast, without divalent cation replenishment, the period of platelet shape-change was prolonged before aggregation began. The aggregation slope was markedly reduced, and maximal aggregation reached only 16.6 ± 17.34%, approximately four-fold lower than that observed with Ca^2+^ and Mg^2+^ replenishment. These findings indicate that, although platelets can undergo aggregation without supplemental Ca^2+^ and Mg^2+^, their response to ADP is markedly impaired, resulting in delayed, unstable, and incomplete aggregation. These results further support the importance of both Ca^2+^ and Mg^2+^ in promoting ADP-induced platelet aggregation response, potentially through distinct but complementary mechanisms.

**Fig. 2.**
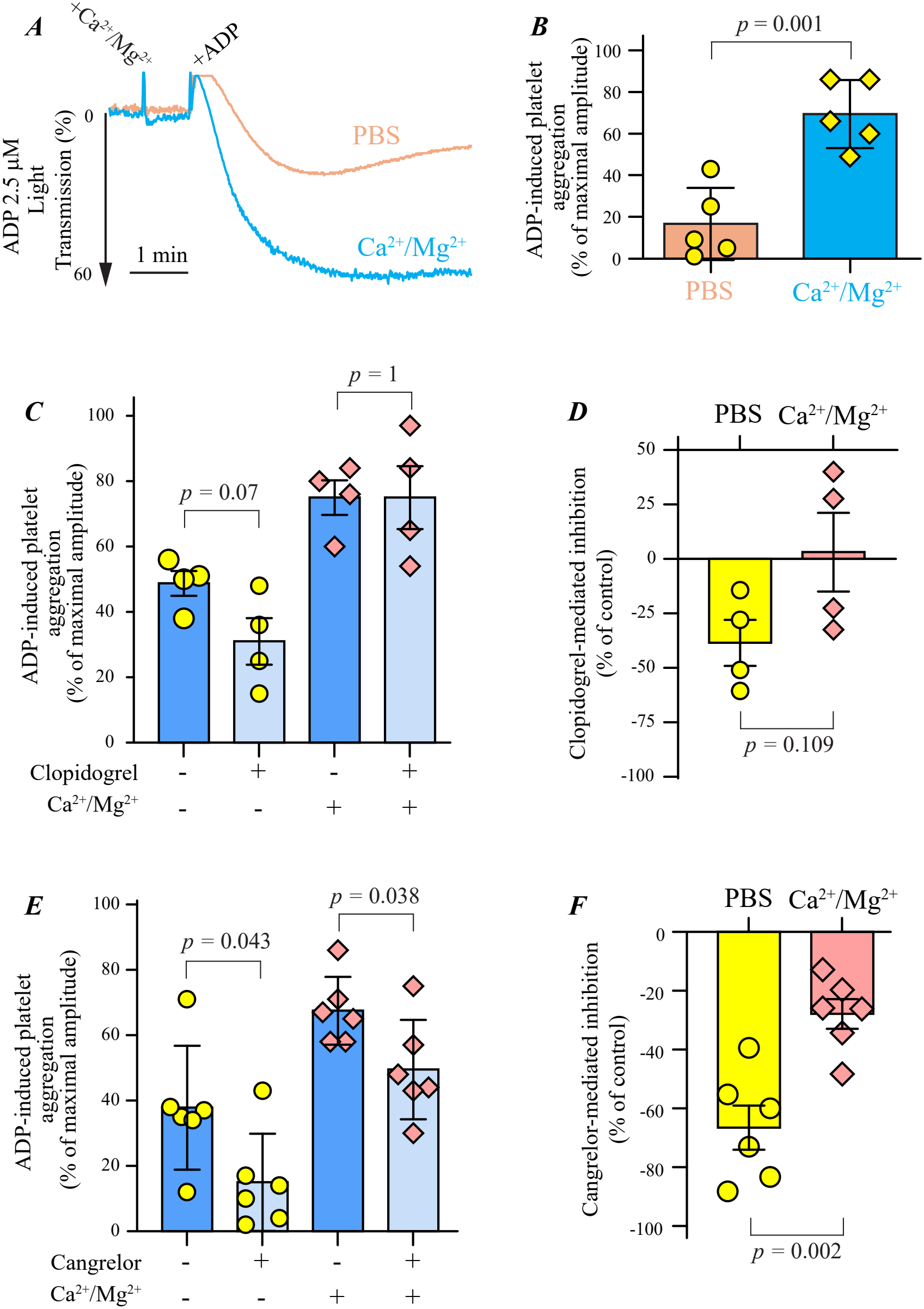
Replenishment of Ca^2+^ and Mg^2+^ promotes optimal ADP-induced platelet aggregation. **(A & B)** PRP (2.5 x 10^8^ platelets/mL) from the same mouse was divided into two 400-µL aliquots and stimulated with ADP (2.5 μM) in the absence or presence of CaCl_2_/MgCl_2_ (1 mM each). Platelet aggregation was monitored at 37 °C with an agitation speed of 1200 rpm by turbidimetric aggregometry. N = 5. **(C & D)** Male WT mice received clopidogrel (10 mg/kg/day) suspended in sodium carboxymethylcellulose (Na-CMC) or vehicle (Na-CMC alone) by oral gavage for three consecutive days. PRP from each mouse was used to assess ADP-induced platelet aggregation with or without Ca²⁺ and Mg²⁺ replenishment (C). The inhibitory effect of clopidogrel was calculated as follows: [(clopidogrel − vehicle control)/vehicle control] × 100% (D). *n* = 4. **(E & F)** Blood was collected from male and female WT mice. PRP from two mice of the same sex was pooled and divided into four 400-µL aliquots. ADP-induced platelet aggregation was assessed in the presence or absence of cangrelor and Ca^2+^ and Mg^2+^ replenishment, as indicated in panel E. The inhibitory effect of cangrelor was calculated as follows: [(cangrelor − vehicle control)/vehicle control] × 100% (F). n = 6.

ADP-induced intracellular Ca^2+^ mobilization is primarily mediated by P2Y_1_/Gαq signaling [36], whereas P2Y_12_/Gαi signaling potentiates this response [19]. To investigate the contribution of P2Y_12_-mediated signaling to the enhanced ADP-induced platelet aggregation following extracellular Ca^2+^ and Mg^2+^ replenishment, WT mice were treated with clopidogrel at a dose of 10 mg/kg/day for three consecutive days [37, 38]. ADP-induced platelet aggregation was subsequently examined in PRP from individual mouse in the presence or absence of Ca^2+^ and Mg^2+^ replenishment. We found that female mice exhibited greater sensitivity to clopidogrel than male mice. At this dose, clopidogrel completely abolished ADP-induced platelet aggregation in female mice, even when the ADP concentration was increased to 10 µM, regardless of Ca^2+^ and Mg^2+^ replenishment (**Supplemental Fig. 2A and 2B**). In male mice, two-way ANOVA revealed that Ca^2+^ and Mg^2+^ replenishment significantly enhanced ADP-induced platelet aggregation (*P* = 0.0002; **Fig. 2C**). Notably, clopidogrel did not significantly inhibit 2.5 µM ADP-induced male platelet aggregation in the presence of Ca^2+^ and Mg^2+^ replenishment but exerted a greater inhibitory effect in the absence of divalent cation replenishment (**Figs. 2C and 2D**).

To further investigate this observation, we examined the effect of cangrelor, a direct-acting P2Y_12_ antagonist, on ADP-induced platelet aggregation. PRP from two mice was pooled and divided into four aliquots, two of which were incubated with cangrelor at a final concentration of 5 nM [39, 40] for 5 min, whereas the remaining two aliquots were treated with PBS as controls. For each treatment, one aliquot was supplemented with Ca²⁺ and Mg²⁺ (1 mM each), whereas the other received PBS, followed by stimulation with 2.5 µM ADP. As shown in **Fig. 2E**, two-way ANOVA revealed significant main effects of Ca^2+^ and Mg^2+^ replenishment (*P* < 0.0001) and cangrelor treatment (*P* = 0.0065) on ADP-induced platelet aggregation. Consistent with the findings obtained with clopidogrel, cangrelor exerted a greater inhibitory effect on ADP-induced platelet aggregation in the absence of Ca^2+^ and Mg^2+^ replenishment than in its presence (**Fig. 2F**). Together, these findings suggest that extracellular Ca^2+^ and Mg^2+^ availability is an important determinant of platelet responsiveness to P2Y_12_ inhibition and that conventional platelet aggregation assays using citrated PRP without divalent cation replenishment may overestimate the inhibitory efficacy of P2Y_12_ antagonists.

### Replenishment of Ca^2+^ and Mg^2+^ promotes optimal ADP-induced signaling in both murine and human platelets

ADP-induced platelet activation involves coordinated activation of the PI3K/AKT pathway and suppression of the cAMP/PKA pathway. We therefore examined how extracellular Ca^2+^ and Mg^2+^ replenishment affects the magnitude and duration of these signaling responses. As shown in **Fig. 3A** and **Supplemental Fig. 3A**, ADP stimulation markedly increased AKT phosphorylation during the early phase (≤3 min), regardless of Ca^2+^ and Mg^2+^ replenishment. However, at later time points (>3 min), AKT phosphorylation was less pronounced in the absence of divalent cation replenishment, suggesting that extracellular Ca^2+^ and Mg^2+^ availability is particularly important for sustaining ADP-induced AKT activation.

**Fig. 3.**
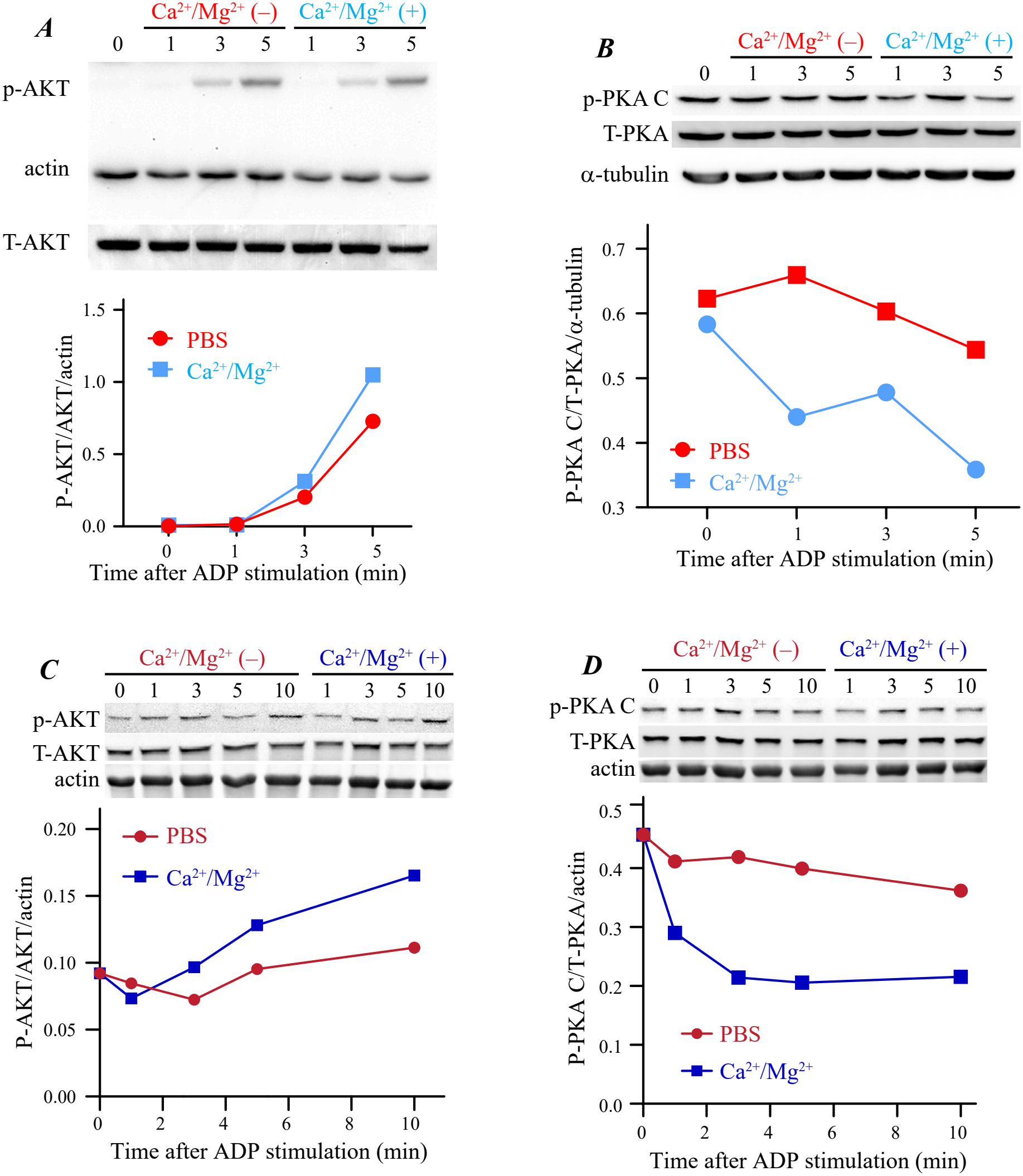
Replenishment of Ca^2+^ and Mg^2+^ promotes optimal ADP-induced signaling in both murine and human platelets. **(A & B)** PRP pooled from 7-8 WT mice was divided into eight 600-µL aliquots and stimulated with ADP (2.5 µM) for 1, 3, and 5 min with or without Ca^2+^ and Mg^2+^ replenishment (1 mM each). Unstimulated PRP with or without divalent cation replenishment served as baseline controls (see Supplemental Fig. 3A). Reactions were terminated by adding EDTA (2 mM final concentration). Platelets were immediately pelleted by centrifugation and lysed in RIPA buffer containing protease and phosphatase inhibitors. Equal amounts of protein (30 µg) were subjected to Western blot analysis using the indicated antibodies. **(C & D)** Nine aliquots of human apheresis platelets (approximately 1 × 10^9^ platelets/mL) were stimulated with ADP (20 µM) with or without Ca^2+^ and Mg^2+^ replenishment for the indicated time periods. Reactions were terminated by adding EDTA (2 mM final concentration). Platelet lysates were prepared and subjected to Western blot analysis as described for murine platelets.

In the presence of Ca^2+^ and Mg^2+^ replenishment, ADP stimulation also markedly reduced PKA C phosphorylation throughout the observation period (**Fig. 3B** and **Supplemental Fig. 3B**), consistent with suppression of the cAMP/PKA pathway downstream of P2Y_12_/Gαi signaling. In contrast, in the absence of divalent cation replenishment, PKA C phosphorylation remained relatively unchanged and at higher levels, suggesting that ADP-induced suppression of the cAMP/PKA pathway was impaired under these conditions.

To determine whether extracellular divalent cation availability similarly regulates ADP-induced signaling in human platelets, we examined AKT phosphorylation in human apheresis platelets following ADP stimulation in the presence or absence of Ca^2+^ and Mg^2+^ replenishment. As shown in **Fig. 3C** and **Supplemental Figs. 3C and 3D**, despite substantial inter-donor variability, ADP induced a time-dependent increase in AKT phosphorylation, consistent with our findings in murine platelets. On average, Ca^2+^ and Mg^2+^ replenishment was associated with higher AKT phosphorylation at each post-stimulation time point, with all three donors exhibiting greater AKT phosphorylation at 10 min than under the corresponding non-replenished conditions.

Similarly, despite substantial inter-donor variability, ADP stimulation induced a time-dependent reduction in PKA C phosphorylation in human apheresis platelets supplemented with Ca^2+^ and Mg^2+^, whereas PKA C phosphorylation remained relatively stable in the absence of divalent cation replenishment (**Fig. 3D** and **Supplemental Figs. 3E and 3F**).

Collectively, these findings suggest that extracellular Ca²⁺ and Mg²⁺ availability has a relatively limited influence on the initial phase of ADP-induced AKT activation, which may involve Gβγ-mediated signaling downstream of both P2Y_1_ and P2Y_12_ receptors. However, extracellular Ca^2+^ and Mg^2+^ replenishment promotes sustained AKT activation and more effective suppression of the cAMP/PKA pathway. These findings underscore the importance of extracellular divalent cation availability for optimal ADP-induced platelet signaling, particularly signaling responses associated with P2Y_12_/Gαi activation.

### Replenishment of Ca^2+^ and Mg^2+^ at physiological concentrations does not directly induce platelet aggregation or promote thrombin-dependent platelet activation

Toyoda et al. reported that supplementation of PRP with 0.1% CaCl_2_ induces both platelet activation and coagulation [41]. Depending on whether anhydrous CaCl_2_ or CaCl_2_·2H_2_O was used, supplementation with 0.1% CaCl_2_ corresponds to an added calcium concentration of approximately 9.0 or 6.8 mM, respectively. These concentrations are approximately three- to fourfold higher than the physiological total plasma calcium concentrations reported in C57BL/6J mice (2.26–2.40 mM) [42] and in humans (2.2–2.6 mM) [43]. Thus, the platelet activation, thrombin generation, and subsequent coagulation observed by Toyoda et al. may be attributable to the high concentration of CaCl_2_ used in their study.

To determine whether Ca^2+^ and Mg^2+^ replenishment alone induces platelet activation, we monitored platelet aggregation for 6 min following supplementation with Ca^2+^ and Mg^2+^, each at a final added concentration of 1 mM. As shown in **Fig. 4A**, the aggregation tracings remained unchanged from baseline throughout the observation period, indicating that combined Ca^2+^ and Mg^2+^ replenishment alone did not induce detectable platelet shape change or aggregation. Given that thrombin is a potent platelet agonist, these findings also suggest that divalent cation replenishment did not generate sufficient thrombin to elicit a detectable platelet response under these experimental conditions.

**Fig. 4.**
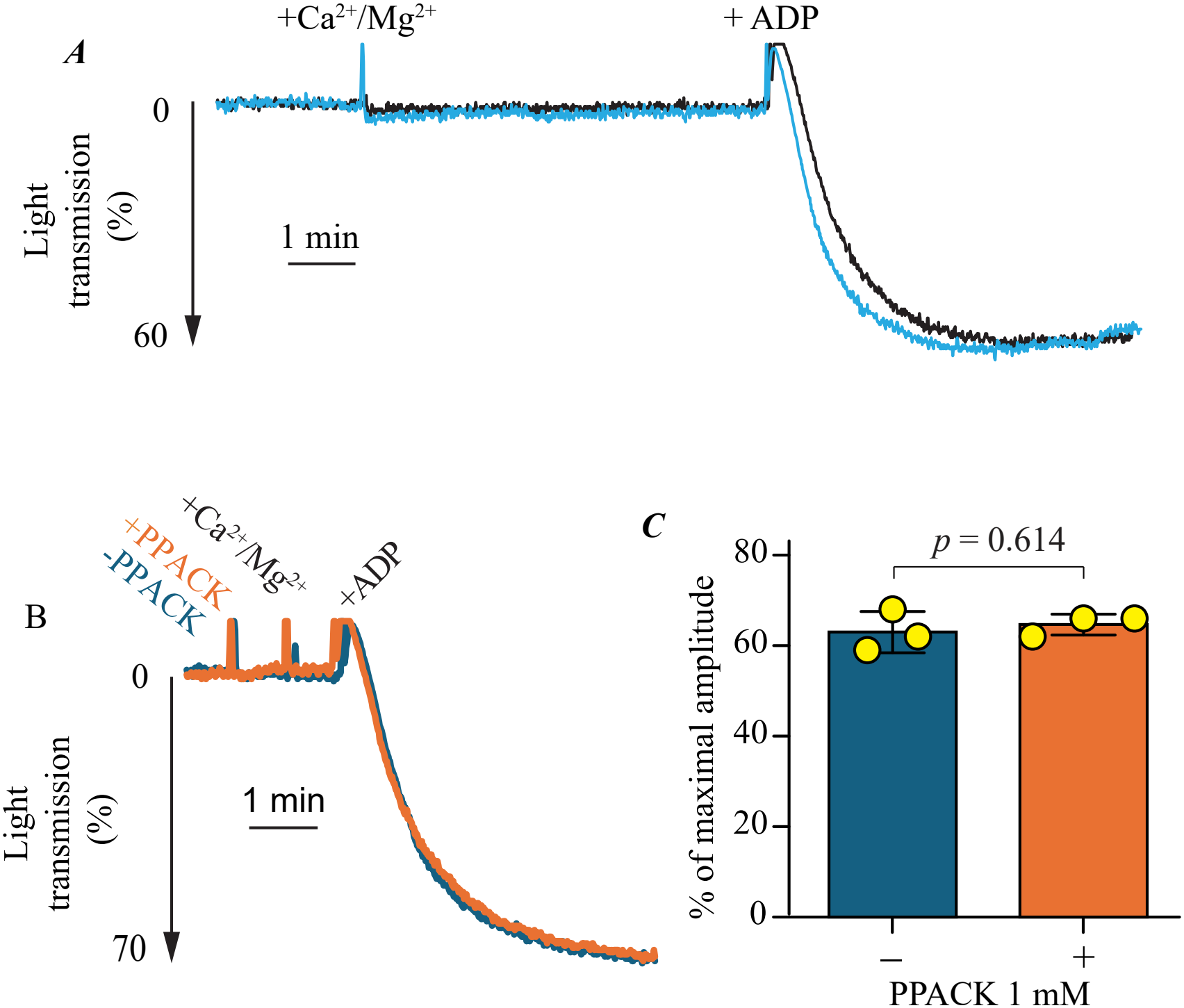
Replenishment of Ca^2+^ and Mg^2+^ at physiological concentrations does not directly induce platelet aggregation or promote thrombin-dependent platelet activation. **(A)** PRP (400 µL; 2.5 x 10^8^ platelets/mL) prepared from two individual mice was used for platelet aggregation assays. Aggregation tracings were continuously monitored for 6 min following Ca^2+^ and Mg^2+^ replenishment and before subsequent ADP stimulation. **(B & C)** PRP from each mouse was divided into two aliquots. One aliquot was pretreated with the selective thrombin inhibitor PPACK (1 µM final concentration), whereas the other remained untreated, followed by sequential addition of Ca^2+^ and Mg^2+^ (1 mM each) and ADP (2.5 µM). *n* = 3.

To further determine whether thrombin activity contributes to ADP-induced platelet aggregation following Ca^2+^ and Mg^2+^ replenishment, we compared aggregation responses in the presence or absence of the selective, irreversible thrombin inhibitor PPACK using paired PRP samples prepared from the same mouse. As shown in **Fig. 4B**, the aggregation tracings were nearly identical between the two conditions. Quantitative analysis further demonstrated that PPACK treatment did not alter ADP-induced platelet aggregation (**Fig. 4C**). Collectively, these findings demonstrate that combined Ca^2+^ and Mg^2+^ replenishment at 1 mM each does not directly induce detectable platelet shape change or aggregation and that the enhanced ADP-induced platelet aggregation following divalent cation replenishment is not attributable to thrombin activity under our experimental conditions.

## Discussion

In this study, we demonstrate that extracellular Ca^2+^ and Mg^2+^ availability is an important determinant of platelet function and responsiveness to P2Y_12_ inhibition. Although replenishment of either Ca^2+^ and Mg^2+^ alone enhanced ADP-induced platelet aggregation, combined replenishment promoted rapid, robust, and irreversible aggregation, suggesting complementary roles for these two divalent cations in platelet activation and stabilization of platelet-platelet interactions. Combined replenishment also enhanced thrombus formation under arterial flow and promoted sustained ADP-induced intracellular signaling, without a detectable contribution of thrombin activity to the enhanced aggregation. Importantly, Ca^2+^ and Mg^2+^ replenishment reduced the apparent inhibitory efficacy of both clopidogrel and cangrelor, suggesting that conventional platelet aggregation assays without divalent cation replenishment may overestimate the inhibitory efficacy of P2Y_12_ antagonists.

The temporal profiles of ADP-induced intracellular signaling provide mechanistic insights into these observations. Early AKT phosphorylation occurred regardless of divalent cation replenishment, potentially reflecting proximal Gβγ-mediated PI3K activation downstream of P2Y_1_ and P2Y_12_ receptors (**Fig. 5**). In contrast, sustained AKT phosphorylation at later time points was enhanced by Ca^2+^ and Mg^2+^ replenishment. Moreover, ADP-induced suppression of PKA C phosphorylation was markedly attenuated in the absence of divalent cation replenishment, suggesting impaired suppression of the cAMP/PKA pathway downstream of P2Y_12_/Gαi signaling. Similar trends in AKT and PKA C phosphorylation were observed in human apheresis platelets. Together with the findings obtained using clopidogrel and cangrelor, these observations suggest that extracellular Ca^2+^ and Mg^2+^ availability is particularly important for optimal P2Y_12_-associated signaling and sustained platelet activation.

**Fig. 5.**
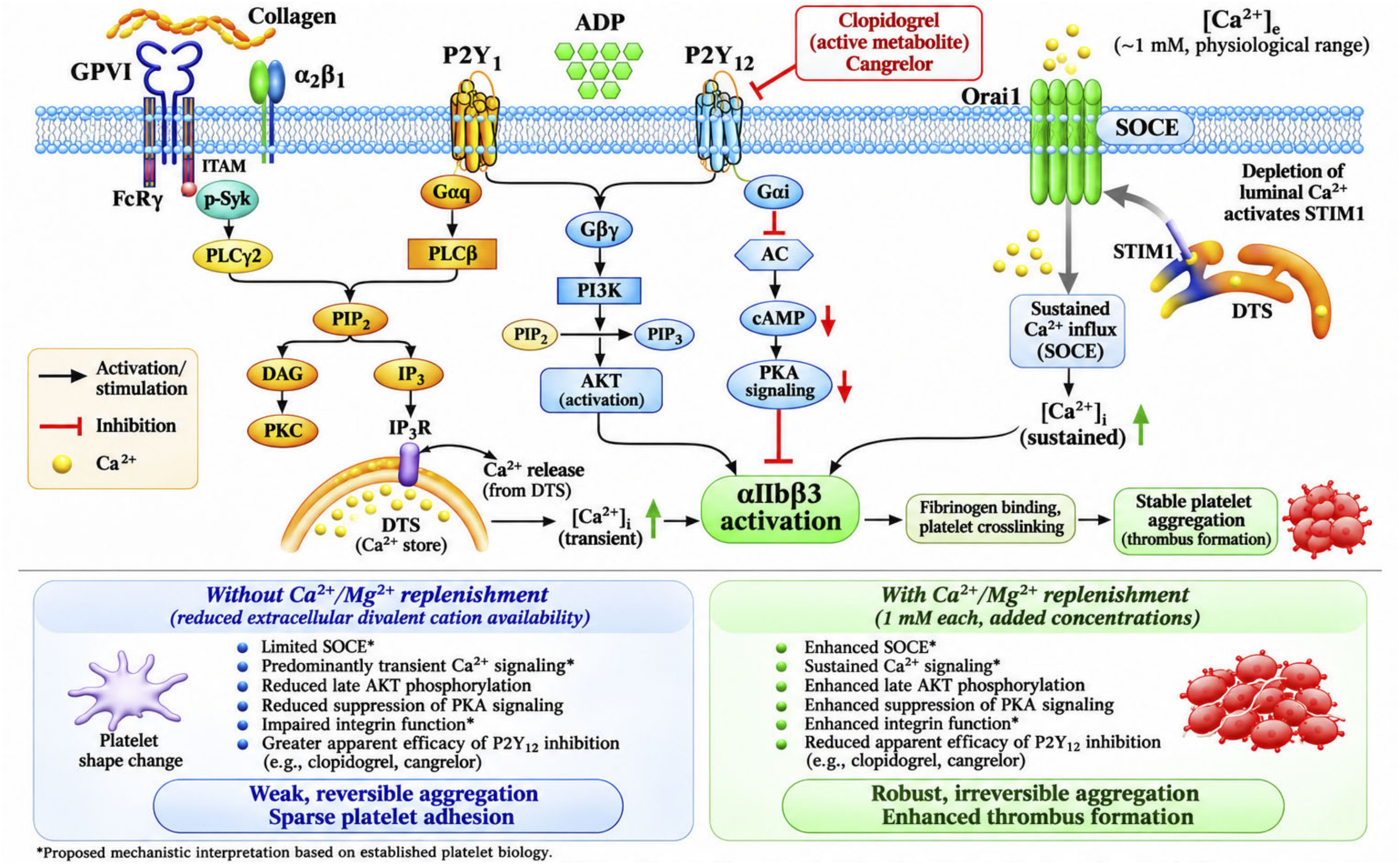
Proposed model of collagen- and ADP-induced platelet signaling and the role of extracellular Ca^2+^ in sustaining platelet activation and stable aggregation. ADP activates P2Y_1_/Gαq signaling to mobilize Ca^2+^ from the dense tubular system (DTS) and P2Y_12_/Gαi signaling to inhibit the adenylyl cyclase/cAMP/PKA pathway. Both receptors can activate PI3K/AKT signaling through Gβγ subunits. Collagen engagement of GPVI and integrin α2β1 promotes PLCγ2-mediated intracellular Ca^2+^ mobilization. Depletion of intracellular Ca^2+^ stores triggers STIM1-Orai1-mediated store-operated Ca^2+^ entry (SOCE), sustaining intracellular Ca^2+^ elevation. The convergence of Ca^2+^ signaling, AKT activation, and suppression of PKA signaling promotes integrin αIIbβ3 activation, fibrinogen binding, and stable platelet aggregation. Reduced extracellular Ca^2+^ availability may compromise sustained platelet signaling and aggregation, thereby increasing the apparent inhibitory efficacy of P2Y_12_ antagonists. Although Mg^2+^ complements the effects of Ca^2+^ on platelet aggregation, its specific regulatory mechanisms are not depicted. ADP, adenosine diphosphate; GPVI, glycoprotein VI; FcRγ, Fc receptor γ-chain; PLC, phospholipase C; PIP, phosphatidylinositol 4,5-bisphosphate; IP, inositol 1,4,5-trisphosphate; IP R, IP receptor; DAG, diacylglycerol; PKC, protein kinase C; AC, adenylyl cyclase; cAMP, cyclic adenosine monophosphate; PKA, protein kinase A; PI3K, phosphoinositide 3-kinase; PIP, phosphatidylinositol 3,4,5-trisphosphate; AKT, protein kinase B; STIM1, stromal interaction molecule 1; Orai1, ORAI calcium release-activated calcium modulator 1. The original schematic was created by the authors and graphically refined using ChatGPT (GPT-6.2, OpenAI). The authors reviewed and verified the scientific content of the final figure.

Several mechanisms may contribute to the complementary effects of extracellular Ca^2+^ and Mg^2+^ on platelet signaling and aggregation. Following P2Y_1_/Gαq-mediated depletion of intracellular Ca^2+^ stores in the dense tubular system (DTS), store-operated Ca^2+^ entry (SOCE) through the STIM1-Orai1 pathway sustains intracellular Ca^2+^ signaling [44, 45] (Fig. 5). Reduced extracellular Ca^2+^ availability may therefore compromise sustained intracellular signaling required for granule secretion, cytoskeletal reorganization, and integrin activation. Furthermore, extracellular Ca^2+^ and Mg^2+^ directly regulate integrin αIIbβ3 ligand binding and function [35, 46]. Enhanced fibrinogen binding and subsequent integrin outside-in signaling may further contribute to sustained AKT activation and stabilization of platelet aggregates. Thus, the complementary effects of these divalent cations may involve coordinated regulation of agonist-induced intracellular signaling and integrin-mediated signaling amplification (Fig. 5). Although a previous study reported that increasing extracellular Ca^2+^ availability attenuates sustained ADP-induced platelet aggregation by accelerating extracellular ADP degradation [47], differences in platelet preparation and divalent cation supplementation may contribute to these apparently divergent findings. Our observations emphasize the importance of considering both extracellular Ca^2+^ and Mg^2+^ availability when evaluating ADP-induced platelet aggregation.

A potential concern associated with divalent cation replenishment in citrated PRP is the activation of the coagulation cascade. Unlike supplementation with high concentrations of CaCl_2_, which has been reported to induce platelet activation and coagulation [41], combined replenishment of Ca^2+^ and Mg^2+^ at 1 mM each did not induce detectable platelet shape change or aggregation in the absence of agonist stimulation. Furthermore, inhibition of thrombin activity with PPACK did not alter ADP-induced platelet aggregation following divalent cation replenishment. Although the concentrations used for supplementation are comparable in magnitude to physiological ionized divalent cation concentrations [48–50]. the resulting free concentrations in citrated PRP were not directly measured. Nevertheless, our findings demonstrate that combined Ca²⁺ and Mg²⁺ replenishment enhances ADP-induced platelet aggregation without introducing a detectable thrombin-dependent contribution.

Our findings have potential implications for the clinical assessment of platelet function and antiplatelet drug efficacy. The greater inhibitory effects of clopidogrel and cangrelor observed in the absence of Ca^2+^ and Mg^2+^ replenishment suggest that conventional platelet aggregation assays using citrated PRP may overestimate the inhibitory efficacy of P2Y_12_ antagonists relative to conditions with greater extracellular divalent cation availability. Consequently, reduced extracellular divalent cation availability may influence the assessment of high on-treatment platelet reactivity and the identification of patients with inadequate responsiveness to P2Y_12_ inhibitors. Further studies using freshly collected human blood samples are warranted to determine whether controlling extracellular Ca^2+^ and Mg^2+^ availability improves the clinical assessment of platelet responsiveness to these drugs.

In conclusion, our findings demonstrate that extracellular Ca^2+^ and Mg^2+^ exert complementary effects on platelet function and that their combined replenishment promotes sustained intracellular signaling, stable ADP-induced platelet aggregation, and thrombus formation under arterial flow conditions. Importantly, extracellular divalent cation availability influences the apparent inhibitory efficacy of P2Y_12_ antagonists. These findings provide mechanistic insights into the regulation of platelet activation by extracellular divalent cations and underscore the importance of controlling Ca^2+^ and Mg^2+^ availability in platelet function assays and the assessment of antiplatelet drug efficacy.

## Author’s contributions

Conception and design: JRC, WL

Data acquisition and analysis: AL, XL, ZP, HY

Data interpretation: JRC, HY, WL

Manuscript drafting: HY, WL.

Critical revision of the manuscript: HY, JRC, WL.

Final approval of the version to be published: JRC, WL.

## Supplemental Figure legends

**Supplemental Fig. 1. Replenishment of Ca^2+^ or Mg^2+^ alone or in combination enhances ADP-induced platelet aggregation. (A & B)** Platelet-rich plasma (PRP) from two WT mice was pooled, adjusted to 2.5 × 10^8^ platelets/mL with the corresponding platelet-poor plasma (PPP), and divided into four 400-µL aliquots. Platelet aggregation was induced by ADP (2.5 µM) following supplementation with PBS (vehicle), CaCl_2_ (1 mM), MgCl_2_ (1 mM), or both CaCl_2_ and MgCl_2_ (1 mM each). Platelet aggregation was simultaneously monitored by light transmission aggregometry at 37 °C under continuous stirring at 1,200 rpm.

**Supplemental Fig. 2. Clopidogrel at 10 mg/kg/day completely abolishes ADP-induced platelet aggregation in female mice regardless of Ca^2+^ and Mg^2+^ replenishment. (A & B)** Female WT mice received clopidogrel (10 mg/kg/day) suspended in sodium carboxymethylcellulose (Na-CMC) or vehicle (Na-CMC alone) by oral gavage for three consecutive days. PRP from each mouse was used to assess ADP-induced platelet aggregation with or without Ca^2+^ and Mg^2+^ replenishment. An additional 10 µM ADP was added to the reaction approximately 4-5 min after the initial ADP stimulation.

**Supplemental Fig. 3. Replenishment of Ca^2+^ and Mg^2+^ promotes optimal ADP-induced signaling in both murine and human platelets. (A & B)** PRP pooled from 7-8 WT mice was divided into eight 600-µL aliquots and stimulated with ADP (2.5 µM) for 1, 3, and 5 min with or without Ca^2+^ and Mg^2+^ replenishment (1 mM each). Unstimulated PRP with or without divalent cation replenishment served as baseline controls. Reactions were terminated by adding EDTA (2 mM final concentration). Platelets were immediately pelleted by centrifugation and lysed in RIPA buffer containing protease and phosphatase inhibitors. Equal amounts of protein (30 µg) were subjected to Western blot analysis using the indicated antibodies. **(C to F)** Nine aliquots of human apheresis platelets (approximately 1 × 10^9^ platelets/mL) were stimulated with ADP (20 µM) with or without Ca^2+^ and Mg^2+^ replenishment for the indicated time periods. Reactions were terminated by adding EDTA (2 mM final concentration). Platelet lysates were prepared and subjected to Western blot analysis as described for murine platelets.

