## Supplementary figures and images for "Extracellular Calcium and Magnesium Regulate Platelet Signaling, Aggregation, and Responsiveness to P2Y_12_ Inhibition"

### Supplemental materials

#### Supplemental Figure 1

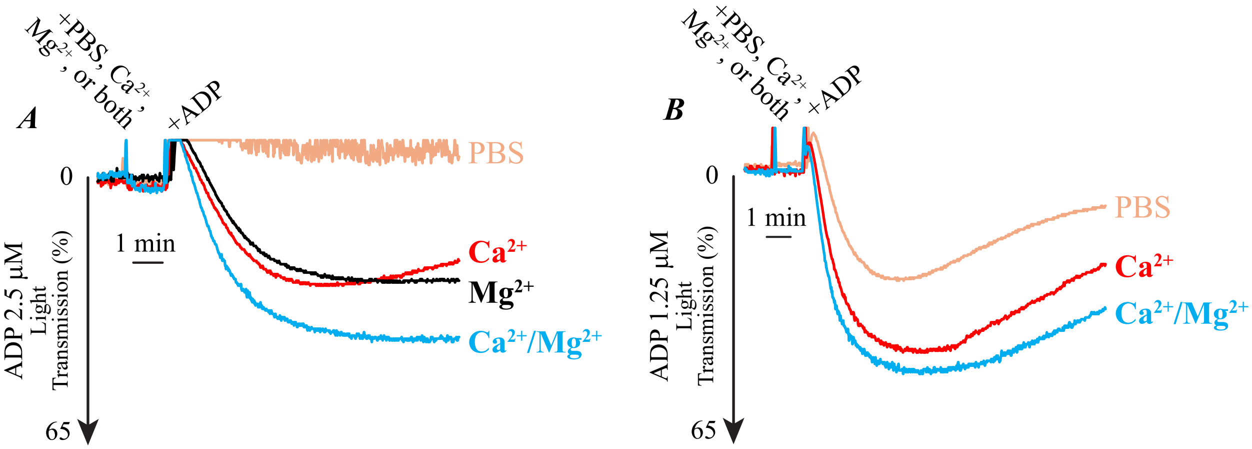

#### Supplemental Figure 2

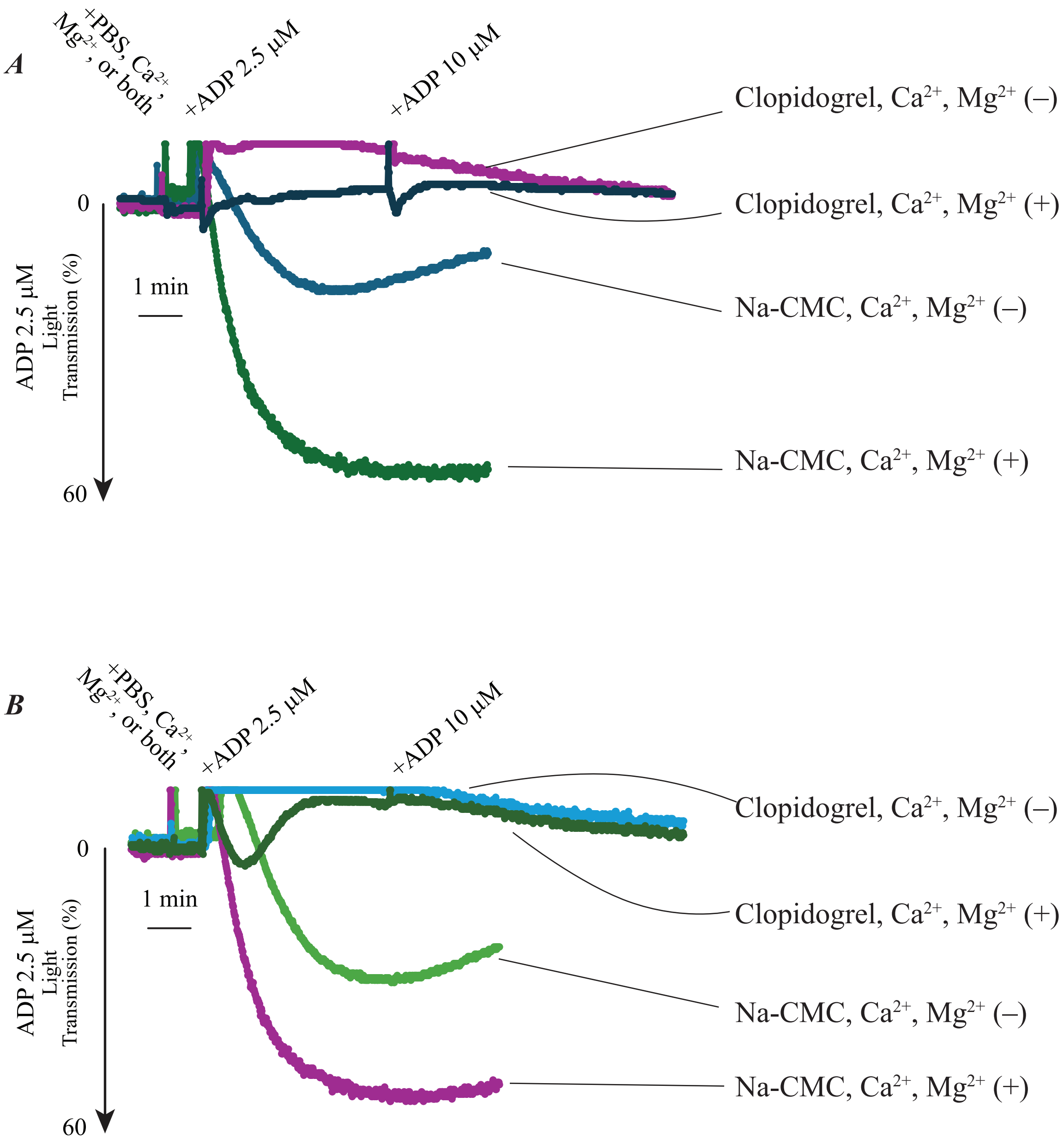

#### Supplemental Figure 3

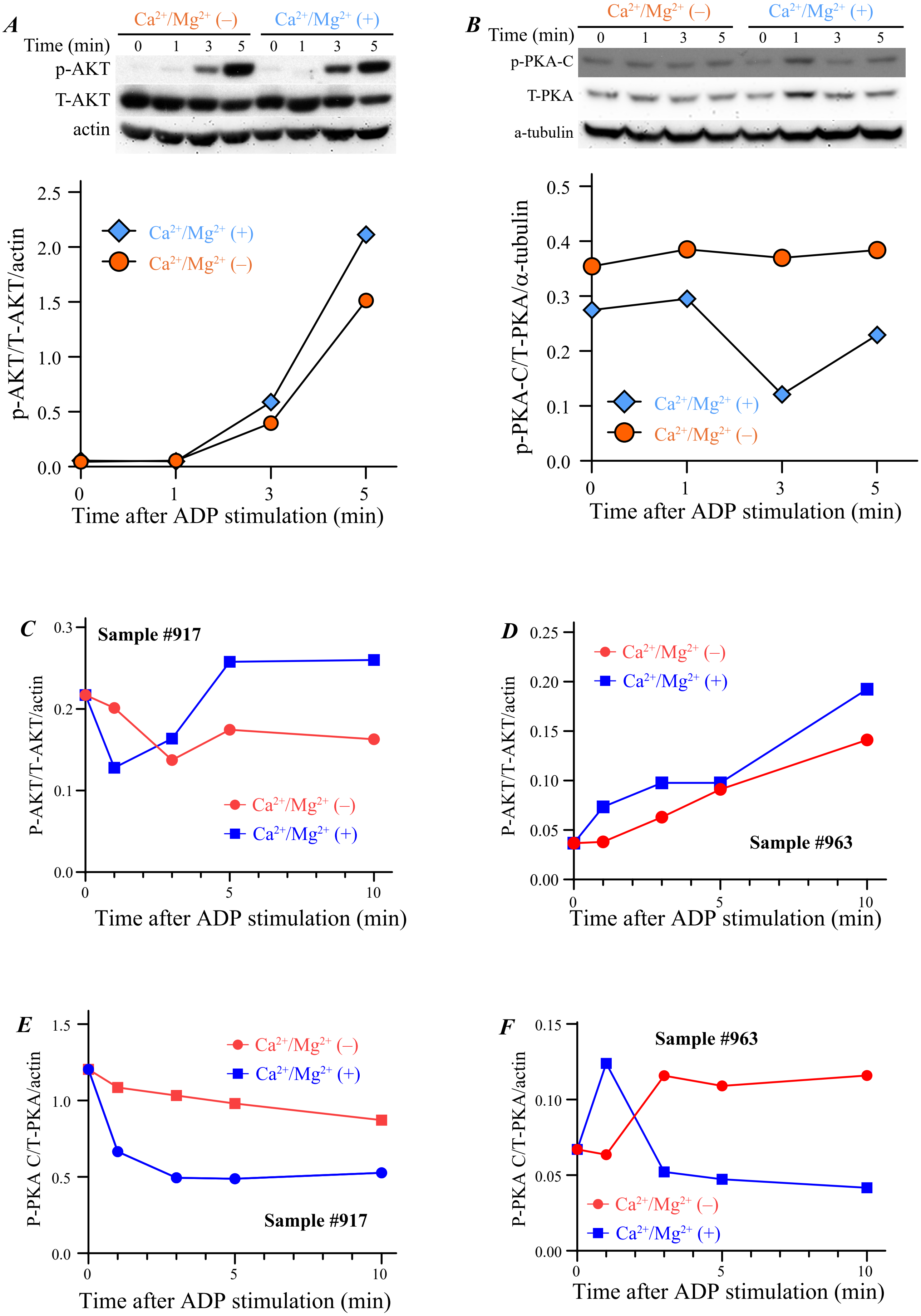
